# Topology-guided 3D structure modeling of canonical and non-canonical G-quadruplexes

**DOI:** 10.64898/2026.12.18.775194

**Authors:** Mariusz Popenda, Dariusz Dziel, Joanna Sarzynska, Marta Szachniuk, Tomasz Zok

**Affiliations:** Institute of Computing Science, Poznan University of Technology, Poznan, Poland; Institute of Bioorganic Chemistry, Polish Academy of Sciences, Poznan, Poland

## Abstract

G-quadruplexes (G4s) are non-canonical nucleic-acid structures built from stacks of G-tetrads. They function in replication, transcription, translation, and telomere maintenance and are promising therapeutic targets. Translating sequence and secondary-structure annotations into reliable three-dimensional representations remains difficult, particularly for non-canonical topologies. We present G4Composer, a topology-guided computational method for automated 3D modeling of canonical and non-canonical DNA and RNA G4s. It accepts a sequence together with a compact topological description and constructs an energy-minimized all-atom model suitable for docking, molecular dynamics, and ligand design. Applied to 322 non-redundant representatives, G4Composer achieved a median all-heavy-atom root-mean-square deviation (RMSD) of 4.50 Å and a median local Distance Difference Test (lDDT) score of 0.58. We obtained these results using experimentally derived parameters and by selecting the best of 12 models independently for each metric. Under an energy-based criterion, these values were 4.93 Å and 0.56. The G4Composer engine is freely available at https://doi.org/10.5281/zenodo.22662319.

**Author summary:** G-quadruplexes are stacks of G-tetrads formed in guanine-rich DNA and RNA. Natural G4s participate in genome regulation and telomere maintenance, whereas engineered G4s function as aptamers for sensing, imaging, and therapeutic development. Determining their three-dimensional shape is essential to understand these functions, but experimental structure determination is slow and many folds remain unsolved. Existing modeling tools often require expert assembly of atomic coordinates or rely on catalogs of predefined templates. We developed G4Composer, a program that builds a complete atomic model from a sequence and a compact description of tetrad base stacking and chain progression. This description can represent unusual features, including interrupted guanine columns, non-guanine tetrads, zero-nucleotide loops, mixed handedness, and flanking duplexes. G4Composer uses established structure-calculation programs for torsion-space construction and energy refinement. We demonstrate that it reproduces experimentally determined folds across a broad set of quadruplexes and captures architectural features beyond canonical templates. It provides a chemically complete starting model for docking, molecular dynamics, aptamer analysis, and ligand design.

## Introduction

The structural diversity of nucleic acids extends beyond the canonical Watson–Crick double helix to non-canonical motifs involved in cellular processes. Among them, G-quadruplexes (G4s) are built from stacks of G-tetrads and occur in both DNA and RNA [1]. Natural G4s contribute to genome regulation, replication, transcription, translation, and telomere maintenance and serve as promising therapeutic targets, whereas engineered G4s act as G-aptamers for diagnostics, biosensing, and therapy [2–7]. The core consists of stacked planar G-tetrads, cyclic arrangements of four guanines held together by Hoogsteen hydrogen bonds and further stabilized by monovalent cations (predominantly K^+^ or Na^+^) coordinated in the central channel [1, 8]. Canonical G4s contain contiguous guanine tracts joined by lateral, diagonal, or propeller loops. In contrast, non-canonical G4s contain interrupted G-tracts, so that one column is assembled from non-contiguous chain segments. They may contain non-G bases in tetrads, bulges, guanine vacancies, snap-backs, zero-nucleotide loops, or auxiliary structural modules [9–14]. Additionally, they can form higher-order structures assembled from multiple G4 units. High structural polymorphism, extreme sensitivity to the chemical environment, and mobile loop and flanking regions make many of these structures difficult to determine experimentally by X-ray crystallography or nuclear magnetic resonance (NMR) spectroscopy.

G4 modeling spans sequence-based identification of putative quadruplex-forming sequences, topology prediction, and three-dimensional structure generation [15, 16]. Current topology predictors recognize only three broad classes: parallel, antiparallel, and hybrid; finer topological distinctions are not captured, and no current method predicts the identity, length, and connectivity of individual loops. Generating reliable 3D atomic models is harder still, as quadruplex folding involves rugged, multi-pathway conformational landscapes [17] and non-canonical folds remain substantially underrepresented in standard structural databases. Existing computational strategies rely on target-specific NMR restraints and restrained molecular dynamics [18], script-based *de novo* builders [19], or web tools such as 3D-NuS and its successor 3D-NuS-Qplex [20, 21]. However, these approaches face fundamental constraints: dedicated web platforms assemble models from predefined template libraries and cannot independently modify tetrad orientation patterns [22, 23], whereas custom scripting and manual assembly require extensive expert intervention to specify atomic spatial coordinates and strand connectivity.

Community benchmarks underscore the difficulty of predicting G4 folds from sequence alone. RNA-Puzzles Round V included Puzzle 23, the Mango-III aptamer (6E8U), which contains an unusual hybrid quadruplex [6, 24]. None of the blind predictions reproduced the experimental topology, and the best model had an RMSD of 8.13 Å. CASP15 included two G4-containing synthetic RNA origami nanostructures: R1126 (Traptamer) and R1136 (Apta-FRET), whose best predictions, obtained with fragment-assembly methods, had RMSDs of 8.90 and 7.20 Å, respectively, while the two leading machine-learning predictions for R1126 had RMSDs of 27.66 and 29.74 Å [25, 26]. More recently, FoldBench evaluated AlphaFold 3, Boltz-1, Chai-1, HelixFold 3, and Protenix across low-homology protein, nucleic-acid, and ligand assemblies [27]. Its G4 targets were among the hardest DNA and RNA monomers for several of these general predictors. A separate protein–aptamer benchmark found that AlphaFold 3 and related methods failed to recover the interface of the thrombin-binding aptamer bound to a nanobody (9GXH) even when ion identities and stoichiometries were supplied [28, 29]. G4 modeling is therefore not a routine extension of duplex or hairpin prediction and requires methods that incorporate topological constraints and ion-dependent stacking geometry.

To address these challenges, we present G4Composer, a topology-guided computational method for the automated three-dimensional structure modeling of canonical and non-canonical DNA and RNA G-quadruplexes. G4Composer bridges the gap between sequence annotation and full atomic coordinate generation by accepting a nucleotide sequence together with a compact topological description encoding tetrad assignments, strand path, and core stacking geometry. We validate G4Composer on 542 experimentally determined structures spanning diverse loop types, interrupted guanine columns, mixed-handedness assemblies, and duplex–quadruplex junctions, benchmarking it against existing G4 modeling tools. The standalone G4Composer tool and complete reproducible benchmark workflows are freely available under an open-source license.

## Materials and methods

### Topological description of a G-quadruplex

A tetrad is the basic building block of a quadruplex. It consists of four nucleobases stabilized by a network of hydrogen bonds and often by nearby cations or ligands. A typical G-tetrad has four guanines in an approximately planar configuration, each bonded to two neighbors through its Watson–Crick and Hoogsteen edges. This hydrogen-bond network has two symmetry-related arrangements, which we call negative (*−*) and positive (+) tetrad orientation [22, 23]. Viewed from the positive Z end of the quadruplex core helical axis, the hydrogen-bond network advances counterclockwise in the negative orientation and clockwise in the positive one (Fig. 1). Independently of the orientation, a positive rise advances the next tetrad along +Z, whereas a negative rise reverses that direction.

**Fig 1.**
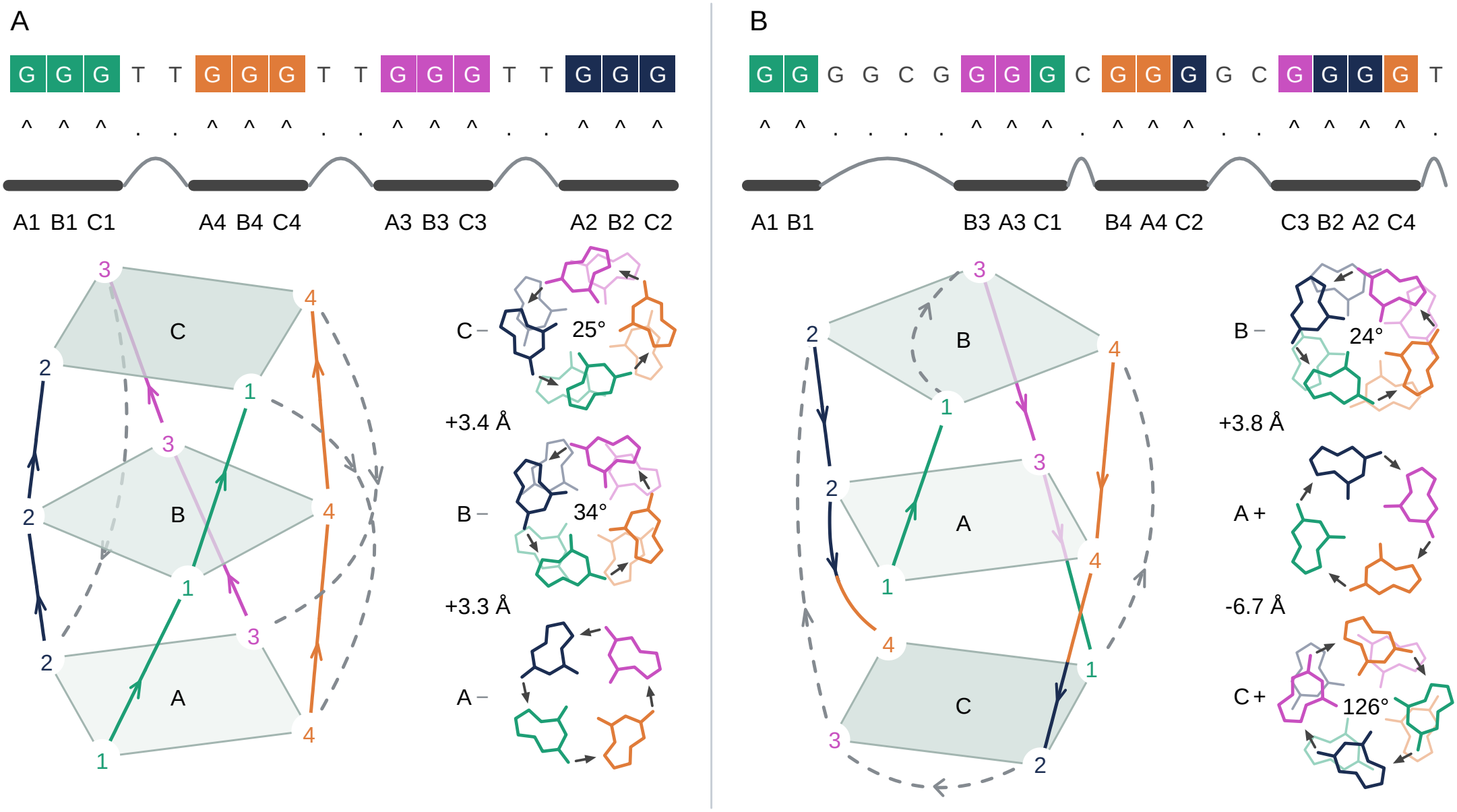
Canonical and non-canonical G-quadruplex architectures generated from single input records. (A) Canonical three-layer parallel quadruplex modeled on 6PNK [30] (orient A*−*, B*−*, C*−* ; rise 3.3 and 3.4 Å; twist 34° and 25°). (B) Non-canonical quadruplex modeled on 7YS7 (orient A+, B*−*, C+; rise +3.8 and *−*6.7 Å; twist 24° and 126°); tetrad C falls below A, so the stack reads C, A, B upwards. Each panel shows the sequence with core residues colored by tetrad-local corner index, the `structure` string, the backbone, and path tokens. Tetrad views give each plane from the top with orient sign, Watson–Crick–Hoogsteen cycle arrows, twist, and signed rise. Spacing is exaggerated and connectors are schematic.

A quadruplex consists of a stack of two or more tetrads. A canonical unimolecular quadruplex folds into four columns joined by exactly three loops. Each loop is one of three types: propeller, lateral, or diagonal [22]. Non-canonical quadruplexes may contain interrupted columns (columns assembled from non-contiguous chain segments), bulges, or non-G tetrads (Fig. 1B). Modified nucleobases may occur in either class and do not by themselves determine that distinction. Non-canonical structures may also contain two stacked blocks, more than three loops, or zero-length loops.

To model these structures, we define a quadruplex by its sequence and the assignment of each guanine to a tetrad. Lower-case input nucleotides specify DNA and upper-case nucleotides specify RNA. Tetrads are labeled A, B, … in sequence order. The topology is a path whose symbols combine a tetrad identifier with a tetrad-local corner index from 1 to 4. The index does not prescribe the order in which corners are visited: because tetrads are independently oriented and cumulatively rotated, residues in one physical column need not share the same index. The canonical example in Fig. 1A uses one index per G-tract and three propeller loops. The non-canonical example changes corner index and plane repeatedly, with a zero-nucleotide V-loop. The path therefore encodes loops, bulges, and column breaks (see supplementary methods).

The `orient` line gives each tetrad’s orientation in build order. Rise translates the next tetrad along the quadruplex core helical axis, and twist rotates it about that axis; both are signed and given in build order rather than spatial order. In the non-canonical example (Fig. 1B), tetrad A is sandwiched between B and C: the negative second rise places C below A, so the spatial order is C, A, B upwards. `Path` is the strongest determinant of the global fold and topology. The `orient` pattern fixes the stacking geometry of the core, and a given topology can be realized by more than one orientation pattern.

The optional `chi` and `sugar` lines set the initial glycosidic conformation and sugar pucker. If omitted, each residue starts from the library value for its sugar type. *Anti* is therefore the default for every residue; *syn* requires direct information in the input.

Explicit *syn*/*anti* and north/south symbols select preset values (see supplementary methods). Upper-case symbols are fixed during torsion-space construction, while lower-case symbols provide only a starting value. In particular, `chi` is not a promise about the final conformation: the geometry imposed by `orient` and `path` can drive a nucleotide toward *syn* where the fold favors it.

### Automated 3D quadruplex structure modeling by G4Composer

Modeling proceeds in three stages (Fig. 2): assembly of the tetrad core from library templates, construction of the sugar-phosphate backbone in torsion-angle space, and refinement in Cartesian coordinates. G4Composer builds the molecule in 5^*′*^ *→* 3^*′*^ order along the prescribed path. The engine reads the `structure` string as a template: parentheses denote canonical Watson–Crick pairs, carets denote tetrad-core residues, and dots denote all remaining residues.

**Fig 2.**
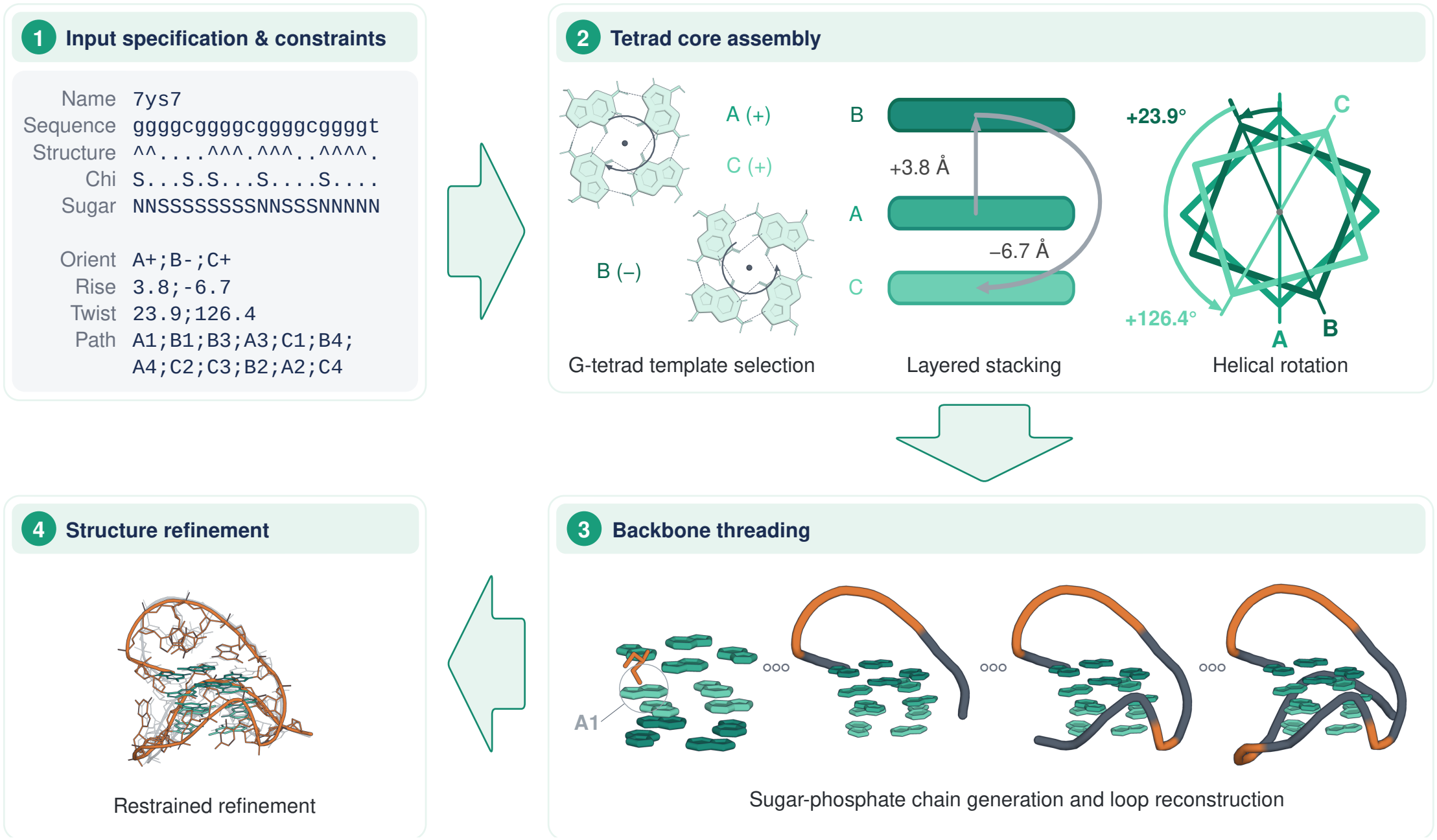
(1) The complete input record for the non-canonical three-tetrad quadruplex 7YS7; (2) assembly of the tetrad core from templates of opposite orientation, selected by the sign in orient (dashed lines, Watson–Crick–Hoogsteen hydrogen bonds; circular arrow, cycle sense), then stacked and rotated by rise and twist; only nucleobases, C1^*′*^, and O4^*′*^ are placed at this stage; (3) backbone threading through the core in path order by per-step torsion-space minimization in CYANA, after 2, 5, 9, and 13 core guanines (green, bases; gray, core backbone; orange, loops); (4) final restrained Cartesian refinement in Xplor-NIH (gray, before; color, after).

Before backbone construction, the engine assembles the complete tetrad core as a composite template at the requested orientations, rises, and twists. The first tetrad is anchored at the origin, so later tetrads need no special handling for atypical build orders. During backbone construction, each caret matches one sequence residue to its placed base, and the `chi` value sets the O4^*′*^ position relative to that base.

The engine builds each canonical Watson–Crick pair in the `structure` string from the internal `bp.lib` library, with restraints that keep the pair planar and hydrogen-bonded. Each pair is linked to the growing backbone in the same way as the other build steps. Its default glycosidic state is *anti* unless *syn* is explicitly requested.

The engine divides the sequence into fragments delimited by the core guanines in path order: each fragment comprises the loop, paired, and overhang nucleotides between two consecutive core guanines and ends with the sugar of the next core guanine. At every build step, the engine places that sugar (ribose or deoxyribose, in the requested pucker) and restrains it onto the anchor, the already-placed tetrad corner, or the canonical-pair partner, while the remaining atoms of the fragment come from the CYANA 2.1 library [31]. The step ends with a torsion-space minimization whose iteration count is set by `iteration` (see supplementary methods). Because each step starts from the conformation relaxed in the preceding step, the `iteration` setting can move a model between very different local minima, and the optimal value depends on the sequence and the fold (Fig. S3). Animations of the core assembly and of the fragment-by-fragment construction are provided as S1 and S2 Movies.

Torsions other than *χ* and *δ* come from the residue library. Xplor-NIH 2.39 [32] then refines the torsion-assembled model in Cartesian space, using restraints on tetrad planarity, Watson–Crick–Hoogsteen hydrogen bonding, and the *χ* and *δ* dihedrals. Each invocation produces one model. The caller constructs the alternative input (see below).

The engine handles unimolecular records of up to 200 nucleotides and up to 26 tetrads, the number of letters available for tetrad labels. Each tetrad must be homogeneous; G-, U-, and T-tetrads are supported.

### Computational experiments

To evaluate G4Composer, we modeled experimentally solved unimolecular quadruplexes available in the Protein Data Bank as of October 2, 2026, using G4Composer 1.0. ElTetrado [33] version 1.12.1 generated the inputs directly from experimental coordinates. The `--g4composer-consistent-mode` switch ensures that sequence, structure, path, orientation, rise, and twist are defined identically. The records also carry experimentally derived `chi` and `sugar` annotations. Every input was built at six CYANA minimization iteration counts (30, 50, 70, 100, 150, and 300) in two modes, standard and alternative, giving 12 models per input. In the alternative mode, orientation, rise, and twist signs are inverted and positions 2 and 4 are exchanged in every path token, so the stack is built downwards from the same anchor rather than upwards. The lowest-RMSD model is used only for reference-assisted analysis; the lowest-energy model is used as the production choice, and the best lDDT model serves as a complementary local-accuracy reference.

From 571 candidate inputs we excluded 23 redundant, multichain, or non-unimolecular entries, plus two 374-nt synthetic RNA origami constructs (7ZJ4 and 7ZJ5). Four further inputs were excluded before modeling: three contain mixed DNA/RNA base pairs that the engine cannot rebuild, and 8DUT chain B is a unimolecular G4 whose biological assembly is dimeric and whose duplex context is completed by the second chain, so a single-chain record would contain its paired arms as unconstrained overhangs. The remaining 542 buildable instances from 403 PDB entries — 414 DNA, 123 RNA, and 5 chimeric; 152 with two tetrads, 326 with three, and 64 with four — clustered into 322 representatives, and all 322 representatives have complete models. Canonical topologies are overrepresented in the PDB by multiple similar folds, whereas non-canonical folds tend to appear as single instances or short variant series, such as fluorogenic aptamers. We therefore clustered the data and report representative-level results separately from an unselected analysis of all 6,504 models. Full per-model tables are archived at https://doi.org/10.5281/zenodo.22662319.

We first grouped inputs with identical sequence, structure, orientation, and path. Within each group, instances became feature vectors of rise values and sine/cosine pairs of twist. We applied Affinity Propagation [34] to an all-vs-all negative squared Euclidean distance matrix, with preference at the median off-diagonal similarity, damping 0.9, at most 2,000 iterations, convergence after 50 iterations, and random seed 0. For the 542 retained instances, this yielded 322 representatives from 322 clusters, all of which have complete models.

We also selected 15 canonical G4 targets for comparison with 3D-NuS-Qplex: the nine used to benchmark that server and six additional structures representing topologies omitted from it. 3D-NuS-Qplex cannot model non-canonical G4s. For each target, we generated a server model and compared it with the G4Composer oracle set. The 3D-NuS-Qplex models were rescored with the same RMSD procedure and the same OpenStructure protocol rather than reusing published values. All 15 targets are canonical because 3D-NuS-Qplex accepts only these structures. Moreover, the server cannot independently control tetrad orientation, which was therefore assessed explicitly in the comparison.

We quantified model quality using all-heavy-atom RMSD, local Distance Difference Test (lDDT), and force-field energy. For RMSD, we superposed the model on the author chain of the deposited biological assembly named in the input record and calculated the RMSD over all heavy atoms present in both structures, including phosphate oxygens. We calculated global lDDT for every model with OpenStructure 2.12.0 [35, 36] using the inclusion radius, distance thresholds, and chain mapping given in the supplementary methods. We first reduced the deposited assembly to the author chain, aligned the reference and model sequences, and normalized only modified reference residue names to their model counterparts. lDDT is a superposition-free local metric and is reported separately from global RMSD.

The energy is a separate Xplor-NIH evaluation of the refined coordinates. We used an input-specific energy threshold adapted from the RNAComposer convention [37], *E*_thr_ = *−*20*N*, where *N* is the number of nucleotides. Values below *E*_thr_ indicate more favorable geometry. With a 10% band, a model is below the threshold when *E <* 1.1*E*_thr_ = *−*22*N*, around it when *−*22*N ≤ E ≤ −*18*N*, and above it when *E >* 0.9*E*_thr_ = *−*18*N*. Energy ranks models within one input and is not an independent measure of stereochemical quality.

Oracle inputs do not guarantee zero RMSD or an lDDT of 1: the records describe the tetrad core, its stacking, glycosidic and sugar states, and canonical pairs, but not the conformations of loops or unpaired flanking ends. Those regions are assembled by the engine. In experimental structures, loops are not merely flexible linkers but often adopt well-defined tertiary conformations stabilized by base stacking, non-canonical base pairing, and capping interactions against the core. Consequently, several models can satisfy the same topological input without reproducing every local interaction of a deposited structure.

## Results

### Evaluation on the complete dataset

Fig. 3 summarizes the performance of G4Composer on 322 Affinity Propagation cluster representatives. We generated all models from oracle inputs, which take sequence, structure, path, orientation, rise, twist, and the `chi` and `sugar` annotations from the experimental structure. For each representative, we selected the best of the 12 models independently by RMSD, lDDT, and energy. The independent best-of-12 medians were 4.50 Å for RMSD and 0.58 for lDDT. The lowest-energy choice had a median RMSD of 4.93 Å and a median lDDT of 0.56, 0.02 below the lDDT-optimal median. Energy also selected the lDDT-optimal model in 87 of 322 cases (27.0%).

**Fig 3.**
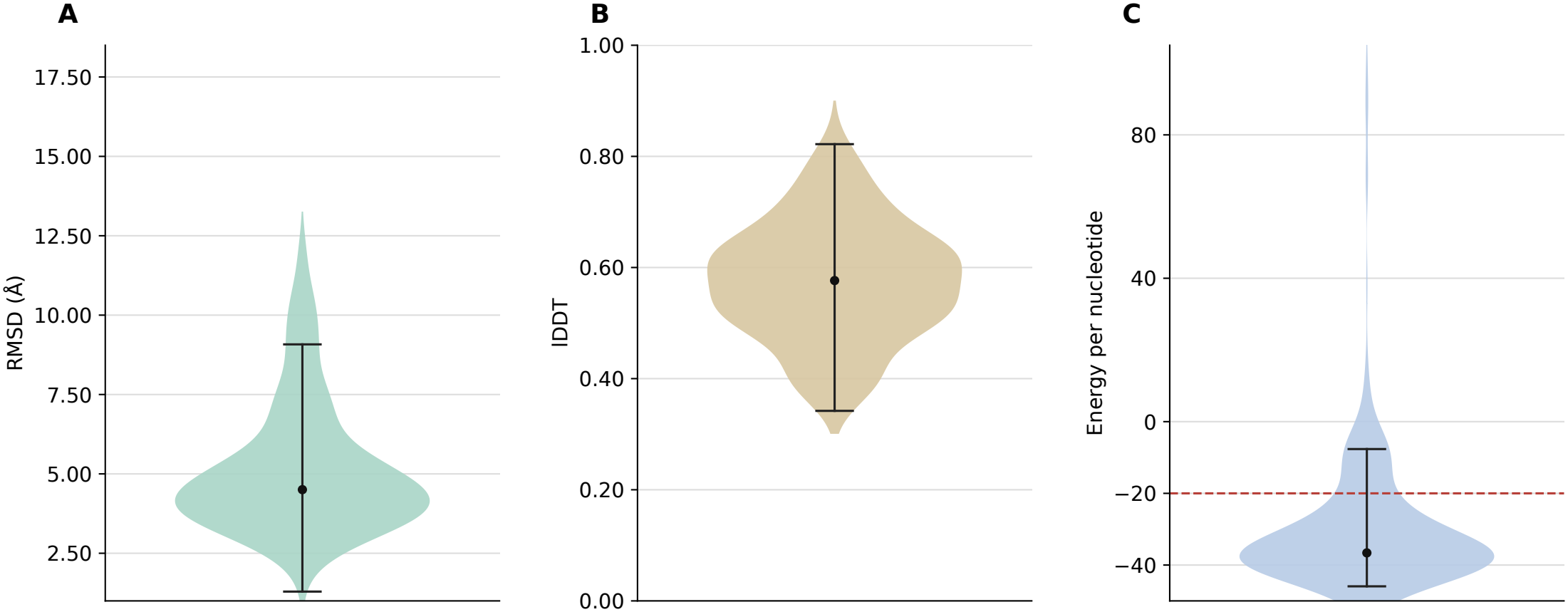
Model quality for 322 Affinity Propagation cluster representatives. (A) Best-of-12 all-heavy-atom RMSD. (B) Best-of-12 lDDT calculated with OpenStructure. (C) Lowest Xplor-NIH energy per nucleotide; the dashed line marks the *−*20 threshold used in the threshold analysis. Each violin summarizes one independently selected model per input, sampled at 30, 50, 70, 100, 150, and 300 CYANA minimization iterations in standard and alternative modes. Dots mark medians (4.50 Å, 0.58, and *−*36.61 per nucleotide); bars span the 1.5-IQR whiskers. Pooled distributions for all 6,504 models without selection are given in Fig. S1 and Fig. S2.

Although the lowest-energy model was also the lowest-RMSD model in only 34 of 322 cases (10.6%), its RMSD was within 5% of the per-input best RMSD in 133 cases (41.3%), within 10% in 189 cases (58.7%), and within 25% in 282 cases (87.6%). The median paired penalty was 0.33 Å (7.3%). Energy therefore usually selects a model close to the best model, even when the two are not identical. The RMSD-selected and lDDT-selected models coincide in 74 of 322 cases, showing that these rankings emphasize different aspects of accuracy.

Without selection, the full pool has a median RMSD of 4.98 Å with an interquartile range (IQR) of 3.41 Å and a median lDDT of 0.52 (IQR 0.24), compared with 4.50 Å and 0.58 for the best of the 12 models (Fig. S1, Table S2). lDDT and RMSD are anti-correlated because higher lDDT and lower RMSD both indicate better agreement (pooled Spearman *ρ* = *−*0.64; median within-input *ρ* = *−*0.41). Energy and RMSD correlate positively but weakly (pooled *ρ* = 0.41; median within-input *ρ* = 0.13), whereas energy correlates much more strongly with lDDT (pooled *ρ* = *−*0.71; median within-input *ρ* = *−*0.70). More favorable energy therefore preferentially identifies locally accurate conformations (Fig. S1, Fig. S2; Table S2).

Using the band defined above, the lowest-energy model was below *−*22*N* in 261 of 322 representatives (81.1%), around the threshold in 8 (2.5%), and above *−*18*N* in 53 (16.5%). The corresponding median RMSDs were 4.50, 8.70, and 9.17 Å, and the median lDDTs were 0.59, 0.53, and 0.42. The separation is evident without representative selection: among all 6,504 models, 3,712 (57.1%) were below *−*22*N*, 102 (1.6%) around, and 2,690 (41.4%) above *−*18*N*, with median RMSD values of 4.34, 7.13, and 7.56 Å and median lDDT values of 0.60, 0.49, and 0.33 (Fig. S2). Energy therefore identifies locally favorable models, although it is not a substitute for a reference comparison.

The tail of the energy distribution has a structural explanation. For 54 of the 322 representatives, no model among the 12 reaches the favorable-energy band, that is, the lowest-energy model of each of these inputs lies above the dashed *−*20*N* line in Fig. 3C. Most of these inputs are fluorogenic aptamers – Mango, Lettuce, Beetroot, Spinach, Corn, Chili, and Broccoli variants – or structures with duplex–quadruplex junctions. In such records the tetrad core is well defined, but the surrounding aptamer or duplex context is not constrained by the record and dominates the score. The same group accounts for most of the poorest-RMSD representatives.

Subgroup medians differed (DNA 4.28 Å, RNA 6.86 Å, chimeric 5.01 Å; two/three/four tetrads 5.55/4.59/3.53 Å; see Table S1). The remaining spread in accuracy is not evidence of unspecified topology: it measures the freedom retained by loops and unpaired flanking segments, which are not completely encoded by the record and can form important interactions with the core. Sequence length contributed to the spread: longer representatives had higher best-of-12 RMSD (Spearman *ρ* = +0.64), lower lDDT (*ρ* = *−*0.53), and higher (less negative) energy per nucleotide (*ρ* = +0.64), and the trends persisted within DNA and RNA, and after accounting for tetrad count (Fig. S4, Table S4). Longer loops and flanking segments add atoms that the input record does not constrain, so raw scores should be compared cautiously across datasets with different length distributions.

Table 1 reports both metrics for four models per target: the 3D-NuS-Qplex model and three G4Composer models selected independently from the 12 oracle-input models by minimum RMSD, maximum lDDT, or minimum energy. The median RMSD/lDDT pairs are 6.05 Å/0.39 for 3D-NuS-Qplex and 4.22 Å/0.54, 4.31 Å/0.57, and 4.55 Å/0.57 for the three G4Composer selections, respectively. The RMSD-selected G4Composer model has lower RMSD than 3D-NuS-Qplex in all 15 rows (two-sided exact sign test *p* = 6.1 *×* 10^*−*5^) and higher lDDT in 14 (*p* = 9.8 *×* 10^*−*4^). The lDDT- and energy-selected models each have lower RMSD than 3D-NuS-Qplex in 14 rows and higher lDDT in all 15. Because the current 3D-NuS-Qplex models for 6R9K and 6R9L are identical, the 15 rows contain 14 distinct server models. A sensitivity test restricted to a single member of the duplicate pair gives *p* = 1.2 *×* 10^*−*4^ for RMSD and *p* = 1.8 *×* 10^*−*3^ for lDDT. For 5LQH, 3D-NuS-Qplex has higher lDDT (0.33) than the RMSD-selected G4Composer model (0.15), but the lDDT-selected G4Composer model reaches 0.43.

**Table 1.**
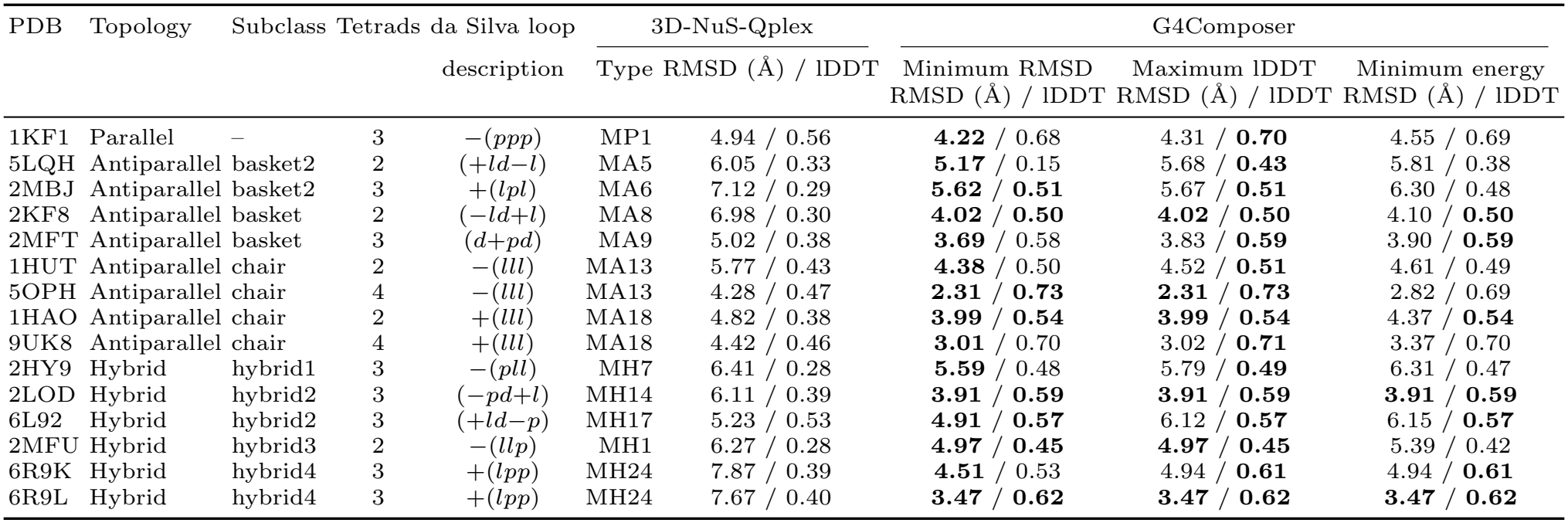
All-heavy-atom RMSD (Å) and lDDT for 15 canonical G-quadruplex targets. Each cell gives RMSD (Å) / lDDT. The 3D-NuS-Qplex pair describes the server model. The three G4Composer pairs describe models selected independently from the 12 oracle-input models by minimum RMSD, maximum lDDT, or minimum energy. Bold values mark the lowest RMSD and the highest lDDT independently across the four models in each row. All targets are canonical because 3D-NuS-Qplex cannot construct non-canonical G4s. Loop progressions use the da Silva loop description [22], in which *p, l*, and *d* denote propeller, lateral, and diagonal loops and the signs encode the progression sense. The Tetrads column gives the tetrad count of each target. 3D-NuS-Qplex types are the server template identifiers. The current 6R9K and 6R9L server models are byte-identical and are scored against their respective experimental structures. The 9UK8 entry uses the 23-nt assembly1-A chain, matching the 23-nt 3D-NuS-Qplex model; assemblies 2-B (23 nt) and 3-C/4-D (24 nt) remain in the full model set.

| PDB | Topology | Subclass | Tetrads | da Silva loop description | 3D-NuS-Qplex |  | G4Composer |  |  |
|  |  |  |  |  | Type | RMSD (Å) / lDDT | Minimum RMSD<br>RMSD (Å) / lDDT | Maximum lDDT<br>RMSD (Å) / lDDT | Minimum energy<br>RMSD (Å) / lDDT |
|---|---|---|---|---|---|---|---|---|---|
| 1KF1 | Parallel | – | 3 | −(*ppp*) | MP1 | 4.94 / 0.56 | **4.22** / 0.68 | 4.31 / **0.70** | 4.55 / 0.69 |
| 5LQH | Antiparallel | basket2 | 2 | (+*ld*−*l*) | MA5 | 6.05 / 0.33 | **5.17** / 0.15 | 5.68 / **0.43** | 5.81 / 0.38 |
| 2MBJ | Antiparallel | basket2 | 3 | +(*lpl*) | MA6 | 7.12 / 0.29 | **5.62** / **0.51** | 5.67 / **0.51** | 6.30 / 0.48 |
| 2KF8 | Antiparallel | basket | 2 | (−*ld*+*l*) | MA8 | 6.98 / 0.30 | **4.02** / **0.50** | **4.02** / **0.50** | 4.10 / **0.50** |
| 2MFT | Antiparallel | basket | 3 | (*d*+*pd*) | MA9 | 5.02 / 0.38 | **3.69** / 0.58 | 3.83 / **0.59** | 3.90 / **0.59** |
| 1HUT | Antiparallel | chair | 2 | −(*lll*) | MA13 | 5.77 / 0.43 | **4.38** / 0.50 | 4.52 / **0.51** | 4.61 / 0.49 |
| 5OPH | Antiparallel | chair | 4 | −(*lll*) | MA13 | 4.28 / 0.47 | **2.31** / **0.73** | **2.31** / **0.73** | 2.82 / 0.69 |
| 1HAO | Antiparallel | chair | 2 | +(*lll*) | MA18 | 4.82 / 0.38 | **3.99** / **0.54** | **3.99** / **0.54** | 4.37 / **0.54** |
| 9UK8 | Antiparallel | chair | 4 | +(*lll*) | MA18 | 4.42 / 0.46 | **3.01** / 0.70 | 3.02 / **0.71** | 3.37 / 0.70 |
| 2HY9 | Hybrid | hybrid1 | 3 | −(*pll*) | MH7 | 6.41 / 0.28 | **5.59** / 0.48 | 5.79 / **0.49** | 6.31 / 0.47 |
| 2LOD | Hybrid | hybrid2 | 3 | (−*pd*+*l*) | MH14 | 6.11 / 0.39 | **3.91** / **0.59** | **3.91** / **0.59** | **3.91** / **0.59** |
| 6L92 | Hybrid | hybrid2 | 3 | (+*ld*−*p*) | MH17 | 5.23 / 0.53 | **4.91** / **0.57** | 6.12 / **0.57** | 6.15 / **0.57** |
| 2MFU | Hybrid | hybrid3 | 2 | −(*llp*) | MH1 | 6.27 / 0.28 | **4.97** / **0.45** | **4.97** / **0.45** | 5.39 / 0.42 |
| 6R9K | Hybrid | hybrid4 | 3 | +(*lpp*) | MH24 | 7.87 / 0.39 | **4.51** / 0.53 | 4.94 / **0.61** | 4.94 / **0.61** |
| 6R9L | Hybrid | hybrid4 | 3 | +(*lpp*) | MH24 | 7.67 / 0.40 | **3.47** / **0.62** | **3.47** / **0.62** | **3.47** / **0.62** |

One of the methodological differences is control of tetrad orientation. The orientation pattern, written as a sequence of +*/−* signs in build order, determines the stacking geometry of the core. 3D-NuS-Qplex assembles models from templates whose orientation pattern is fixed for a given fold type. It offers no way to modify a pattern independently. G4Composer is topology-guided: it builds the core from the orientation pattern supplied in the input record, and minimization does not alter that pattern, so the model keeps the experimental one. The orientation patterns of the server models, read from their coordinates, do not always match the experiment: for 2MBJ the experimental pattern is (+*/* + */−*) whereas the server pattern is (+*/− /*+), and for 2MFT it is (+*/− /−*) rather than (+*/− /*+) (6R9K is discussed below). The largest oracle-input RMSD improvements were for 6R9L (4.20 Å), 6R9K (3.36 Å), 2KF8 (2.96 Å), and 2LOD (2.19 Å). For 6R9K and 6R9L, the improvement is dominated by the flanking duplex stem: the server leaves the stem-forming arms as single strands, whereas G4Composer builds the canonical pairs.

### Comparison with FoldBench

We next compared G4Composer with the five general all-atom predictors that FoldBench evaluated on its twelve G4 targets (nine DNA G4 monomers and three RNA G4 targets; Table S3) [27]. The best-of-12 G4Composer lDDT ranged from 0.36 to 0.82 across the eleven targets for which models were available. G4Composer matched or exceeded all five FoldBench methods for 8FHX, 8FI1, 8FI8, 8G2N, 8P6B, 8TWH, 7SXP, and 8UTG. A general method scored marginally higher for 8D78 (Protenix, 0.86 versus 0.82), 8D79 (AlphaFold 3, 0.84 versus 0.81), and 8TAA (AlphaFold 3, 0.64 versus 0.63). The remaining RNA target, 7ZJ4 (R1136), is a 374-nt synthetic origami construct that was excluded from the modeling set. G4Composer’s predictions are reference-assisted rather than blind: it receives the experimental topology, whereas the general methods do not. The comparison tests whether topology-guided assembly can recover accurate local G4 geometry, not sequence-only prediction accuracy.

### Selected non-canonical examples

The three structures below test different parts of the input language: 7YS7 combines three canonical loop types with a zero-nucleotide V-loop and an interrupted column, 8TAA stacks parallel subunits of opposite handedness, and 6R9K joins a quadruplex core to a Watson–Crick duplex. Each is specified by one ElTetrado-derived record. Captions report the best-of-12 RMSD (global) and lDDT (local). In Figs. 4–6, nucleobases are colored according to the ONZ tetrad classification [12]: dark blue marks O^+^, dark orange Z^+^, and light orange Z^*−*^.

**Fig 4.**
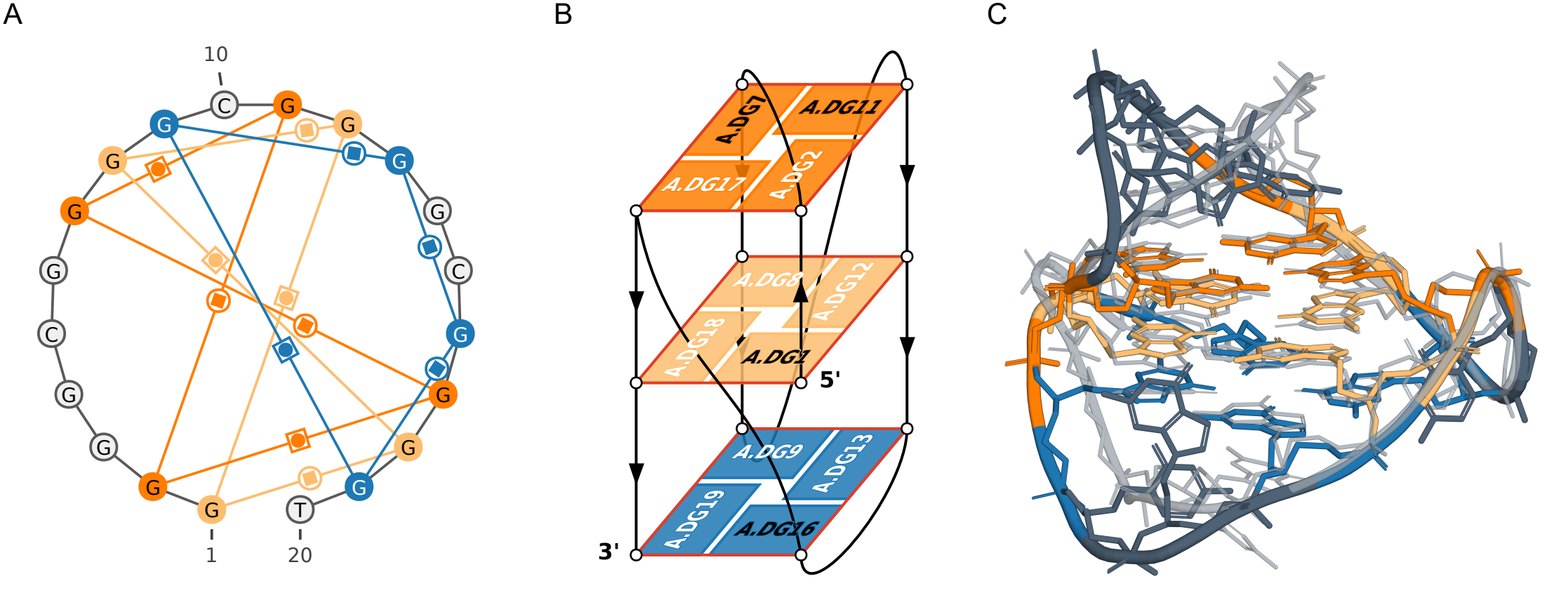
Non-canonical G-quadruplex architecture illustrated by 7YS7 [38]. (A) Reference secondary structure and (B) tetrad arrangement, generated with DrawTetrado via WebTetrado, show the diagonal G3-G4-C5-G6 loop, the propeller and lateral loops, the zero-nucleotide V-loop, and the interrupted G16–G1–G2 column. (C) Superposition of the G4Composer model (colored) and the experimental reference (gray): best-of-12 RMSD 3.56 Å, lDDT 0.64.

The 7YS7 structure is a three-tetrad G4 that the RET oncogene primer forms in Na^+^ solution [38]. Its diagonal loop, G3-G4-C5-G6, connects the core residues G2 and G7. C10 follows G9 and forms a one-nucleotide propeller loop, G14 and C15 form a lateral loop, and loop 4 runs directly from G16 to G17 (Fig. 4A,B). The resulting zero-nucleotide V-loop turns sharply across all three tetrad planes. The structure contains an interrupted G-column: G16 and the G1–G2 pair form two disconnected segments of one physical column. The record uses orient `A+;B-;C+`, rise `3.8;-6.7`Å, and twist `23.9;126.4`° (see supplementary methods). The negative second rise places C below A, giving the upward order C, A, B. The model reproduces the overall fold (Fig. 4C), with best RMSD 3.56 Å and lDDT 0.64.

The 8TAA structure is a 1.45 Å X-ray structure of the SLC2A1 promoter sequence G(TGG)_3_TGA(TGG)_4_ [39]. Its four tetrads form two parallel subunits of opposite handedness, joined by A13: an upper left-handed (LH) block derived from left-handed G4 (LHG4) motif 1 [40], and a lower right-handed (RH) block from (TGG)_4_. All guanines are *anti* and all sugars are south, so backbone twist, rather than a *syn*/*anti* switch, carries the LH geometry. The LH block contains the split guanine pair G1/G12, required for LHG4 stabilization, and single-thymine loops cap the outer tetrad. The record starts from an interior tetrad and is built outward (see supplementary methods). Negative rises place later tetrads on the opposite side of the anchor, and the twist sign change marks the LH-to-RH junction. The model reproduces both subunits and the junction (Fig. 5C), with best RMSD 3.52 Å and lDDT 0.63. The 8TAA structure also occurs in the FoldBench DNA-monomer set: the five general all-atom methods reported lDDT values from 0.00 to 0.64, whereas G4Composer reaches 0.63 with an oracle topology (Table S3). The comparison therefore shows that local accuracy is achievable, but it is not a blind benchmark.

**Fig 5.**
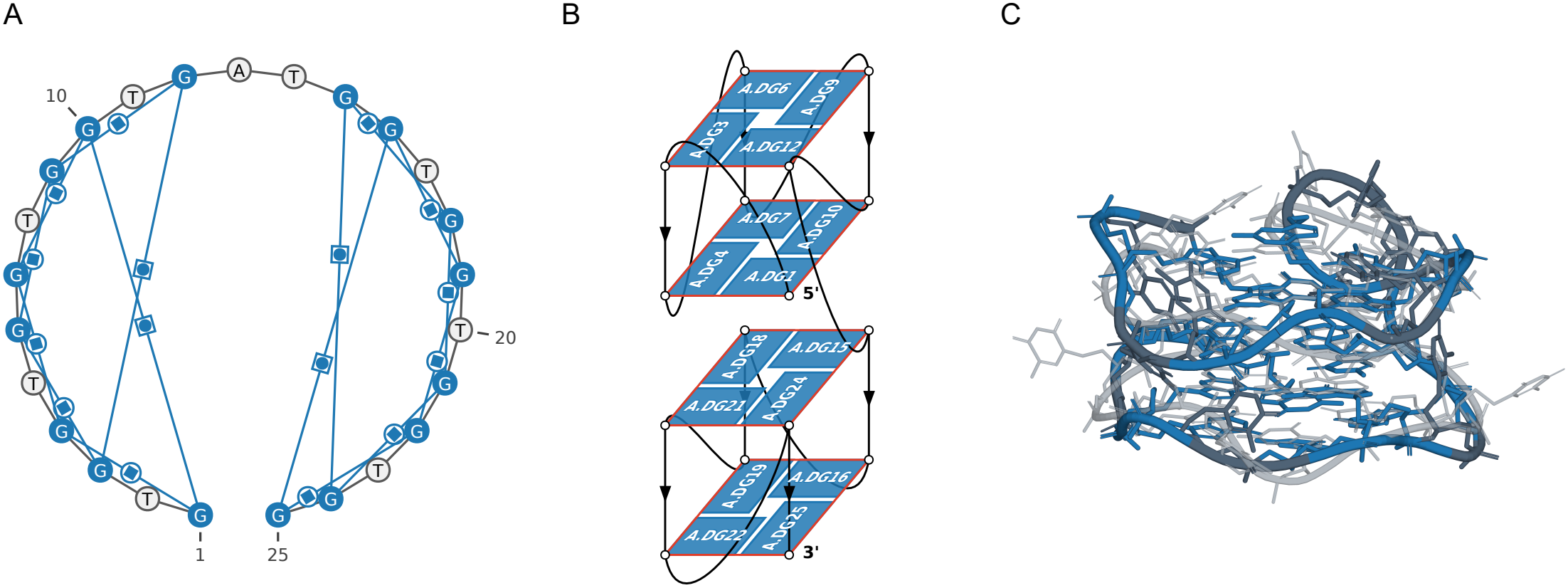
Combined left- and right-handed G-quadruplex modules illustrated by 8TAA [39]. (A) Reference secondary structure and (B) tetrad arrangement, generated with DrawTetrado via WebTetrado, show the four tetrads divided into an upper LH block derived from LHG4 motif 1 and a lower RH block. (C) Superposition of the G4Composer model (colored) and the experimental reference (gray): best-of-12 RMSD 3.52 Å, lDDT 0.63.

The 6R9K structure is a solution NMR structure of a 25-mer in which a three-tetrad G4 is flanked by a four-base-pair Watson–Crick stem [41]. The 5^*′*^ GCGT and 3^*′*^ ACGC overhangs pair as G1-C25, C2-G24, G3-C23, and T4-A22, while the central guanines form a hybrid G4 with a lateral-propeller-propeller architecture (da Silva +(*lpp*)). The complementary flanks are decisive: without them, the same core folds into a single parallel G4. The record makes the duplex explicit in the structure line `((((^^^...^^^.^^^.^^^))))`; the core path and the three-nucleotide lateral loop are given in the supplementary methods. Two 8-bromoguanosines, BGM6 and BGM7, occur in the core; together with G5, they are the three *syn* residues. Bromine substituents are not represented explicitly. The `chi` annotation provides starting *syn* values at G5, BGM6, and BGM7, but `orient` and `path` also constrain the local geometry that favors this conformation. This is the most demanding case: the core does not constrain the independently folded stem, and the junction is underdetermined. The best model has RMSD 4.51 Å and lDDT 0.53 (Fig. 6C); an lDDT-optimal member of the 12 models reaches 0.61. The 3D-NuS-Qplex model for this target carries the orientation pattern (+*/* + */−*) rather than the experimental (+*/* + */*+); it reaches 7.87 Å and lDDT 0.39 (Table 1).

**Fig 6.**
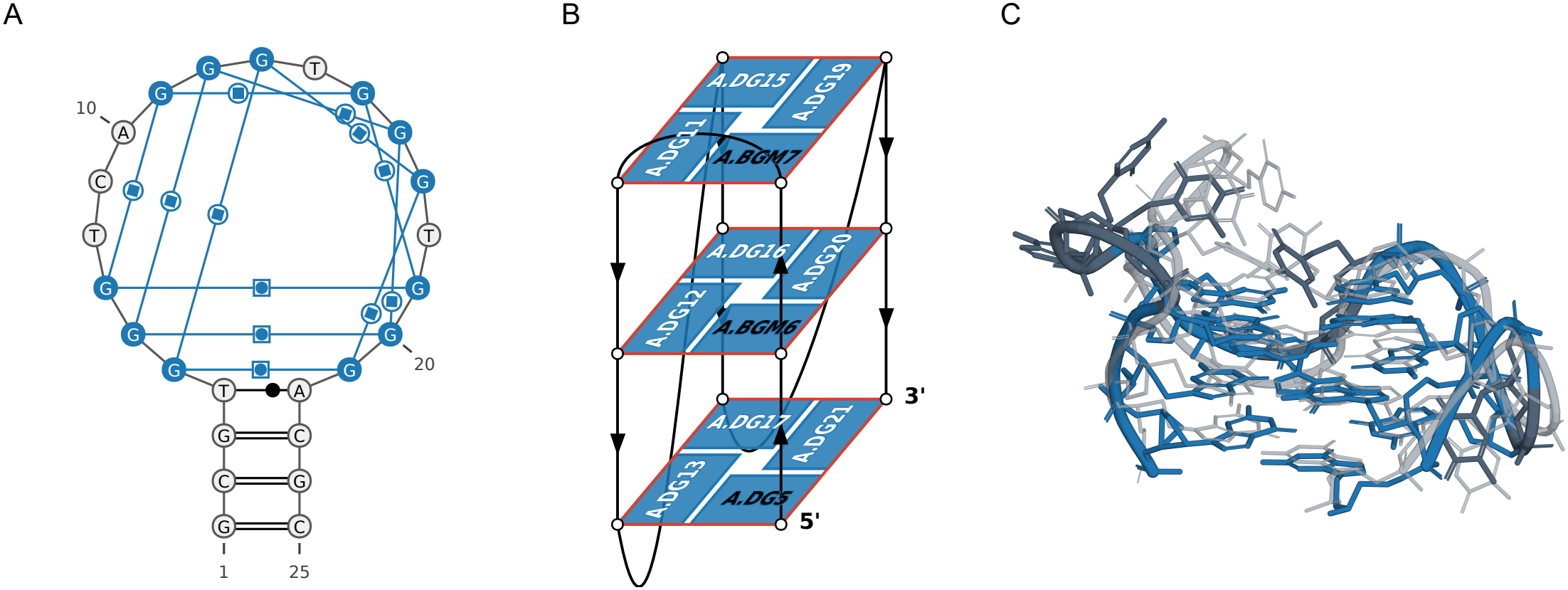
A G-quadruplex–duplex junction illustrated by 6R9K [41]. (A) Reference secondary structure, generated with DrawTetrado via WebTetrado, shows the three-tetrad core and four flanking Watson–Crick pairs forming a stem. (B) Arrangement of the three tetrads with the two 8-bromoguanosines (BGM6 and BGM7). (C) Superposition of the G4Composer model (colored) and the experimental reference (gray): best-RMSD model RMSD 4.51 Å, lDDT 0.53; lDDT-optimal model 0.61.

These cases demonstrate that the same record format covers interrupted connectivity, mixed handedness, and a base-paired auxiliary module. Fidelity varies by region: the tetrad core and path constrain the global architecture most strongly where no second module is present, whereas the duplex–quadruplex junction in 6R9K remains least constrained. The different responses of RMSD and lDDT show that the two scores are complementary. Neither can replace the other, so both should be reported.

## Discussion

G4Composer can realize a wide range of experimentally observed topologies when the input record supplies them. More importantly, the record need not specify every torsion angle: the assignment of guanines to tetrads and the path that orders them are often sufficient to recover the global fold, provided the geometry is reasonable. Sequence-only fold prediction is a separate problem. The combination of `orient` and `path` is especially powerful because it fixes the orientation pattern and connectivity while minimization explores local backbone and loop conformations.

The two accuracy metrics answer different questions. Best-of-12 RMSD has a median of 4.50 Å, whereas best-of-12 lDDT reaches 0.58. Energy selection gives 4.93 Å and 0.56, respectively, and the lowest-energy model is the lDDT-optimal model in 27.0% of representatives. Energy also stays within 5% of the best RMSD for 41.3% of representatives. It is therefore a useful ranking signal, especially for local accuracy, but it is not an independent validation of stereochemistry. The threshold analysis makes this distinction practical: below-threshold models have lower median RMSD and higher median lDDT than above-threshold models.

The 3D-NuS-Qplex comparison emphasizes a separate design issue. A template library can cover many folds, but its orientation patterns are fixed. G4Composer builds from the orientation pattern supplied in the record. Across selection by RMSD, lDDT, or energy, its median RMSD is 4.22–4.55 Å and its median lDDT is 0.54–0.57, compared with 6.05 Å and 0.39 for 3D-NuS-Qplex. Those 15 targets were chosen for topology coverage rather than at random, and oracle inputs provide information unavailable in a blind prediction, so these values should be interpreted as a test of model realization rather than a universal performance ranking.

Finally, even the best oracle input does not define everything about an experimental G4. Loops and flanking unpaired ends are not encoded exhaustively, but they pack against the core, interact with ions or ligands, and contribute to local geometry. The joint use of RMSD and lDDT exposes this distinction: global topology is usually reproduced well, whereas local choices remain the dominant source of variation.

Future work will add a web interface for users without command-line or container expertise, automatic template matching that proposes topological parameters for homologous folds while leaving the final choice to the user, and support for mixed tetrads such as G–C–G–C, bimolecular and tetramolecular quadruplexes, and sequences longer than 200 nucleotides. A further direction is the principled selection of default geometric parameters when experimental rise, twist, orientation, or sugar information is unavailable, so that sequence-derived inputs can move beyond the oracle setting evaluated here.

## Data availability

All experimental structures analyzed are publicly available from the RCSB Protein Data Bank, and their accession codes are listed in the input records. The G4Composer 1.0 source, input records, cluster assignments, per-model RMSD, lDDT and energy values, analysis scripts, the fifteen 3D-NuS-Qplex models, and model coordinates are archived at https://doi.org/10.5281/zenodo.22662319. FoldBench values were taken from its published source data [27]; our lDDT values were recalculated with OpenStructure. Animations of stages 1 and 2 are also available in the GitHub repository (https://github.com/mkdewe/G4Composer).

The G4Composer engine, container recipe, command-line wrappers, documentation, and example inputs are included in the same archive under the MIT License. The engine drives CYANA 2.1 (commercial, separate academic and commercial terms) and Xplor-NIH 2.39 (free for non-profit institutions, registration required). Neither can be redistributed, but the Docker workflow accepts local installations as build contexts. OpenStructure 2.12.0, used only for lDDT scoring, is available as a separate public container image.

## Supporting information

### Supplementary methods

Input records, implementation details, pooled-analysis methods, sequence-length dependence, and case-study parameters. Complete input records for the structures discussed in the main text, canonical-pair and tetrad-core construction rules, torsion-angle conventions, the lDDT protocol, and the pooled energy-threshold analysis.

**S1 Fig. Whole-dataset model accuracy**. Unselected RMSD and lDDT distributions for all 6,504 models, the lDDT–RMSD relationship, and within-input correlations.

**S2 Fig. Energy-threshold analysis**. Energy per nucleotide relative to *−* 20*N*, accuracy by threshold group, and energy–accuracy correlations for all models.

**S3 Fig. Effect of the CYANA minimization iteration count and mode**. Median RMSD and lDDT with interquartile bands for the six iteration counts in the standard and alternative modes.

**S1 Table. Subgroup accuracy of G4Composer models**. Median RMSD and lDDT for minimum-RMSD, best-lDDT, and energy-selected representatives.

**S2 Table. Whole-dataset statistics**. Pooled RMSD and lDDT summaries, iteration-count and mode medians, and threshold-group statistics.

**S3 Table. Comparison with FoldBench**. Nine DNA and three RNA G4 targets evaluated in FoldBench with five all-atom methods, and G4Composer RMSD and lDDT values for the eleven targets with models.

**S4 Fig. Sequence-length dependence**. Best-of-12 RMSD, best-of-12 lDDT, and minimum energy per nucleotide versus input sequence length for the 322 representatives, with quartile medians and interquartile ranges.

**S4 Table. Sequence-length correlations and quartile summaries**. Spearman correlations for representative and input sets, including partial correlations controlling for tetrad count, and median metrics by sequence-length quartile.

**S1 Movie. Assembly of the tetrad core**. Placement of tetrad templates by orientation sign, stacking by rise and rotation by twist (Fig. 2, step 2).

**S2 Movie. Fragment-by-fragment backbone construction**. Completion of successive fragments, restraint of their terminal sugars onto the tetrad corners or base-pair partners, and minimization of each fragment in torsion-angle space in CYANA (Fig. 2, step 3).

